# A near-chromosome-scale genome assembly of the polyphagous moth *Thysanoplusia intermixta*

**DOI:** 10.64898/2026.12.23.776343

**Authors:** Kouhei Toga, Takuma Sakamoto, Miyuki Kanda, Hiroko Tabunoki, Hidemasa Bono

## Abstract

*Thysanoplusia intermixta* (Lepidoptera: Noctuidae) is a polyphagous moth and a natural host of the polyembryonic parasitoid wasp *Copidosoma floridanum*. Genomic resources for this species remain limited, although they could facilitate molecular analyses of its adaptation to host plants and its parasitoid–host interactions. Therefore, we generated a genome assembly of *T. intermixta* using PacBio high-fidelity sequencing and Hi-C scaffolding. The assembled genome was 442.3 Mb in size. Benchmarking Universal Single-Copy Orthologs (BUSCO) analysis revealed high completeness (98.4%). Furthermore, BRAKER4 predicted 19,638 protein-coding genes. The Hi-C contact map supported the near-chromosome-scale assembly. Synteny analysis of *Bombyx mori* and four noctuid species (*Spodoptera frugiperda, Helicoverpa zea, Mythimna loreyi*, and *Phlogophora meticulosa*) further showed that *T. intermixta* scaffolds exhibited broadly similar syntenic patterns to the chromosome-level assemblies of these species. This genomic resource will help elucidate the molecular mechanisms underlying the biology of this pest insect and its interactions with parasitoids. This will contribute to the improvement of pest management strategies.

## Introduction

*Thysanoplusia intermixta* is a polyphagous moth belonging to the family Noctuidae and subfamily Plusiinae^1^. Despite its ecological relevance and broad host range, the genomic resources for this species remain limited. A high-quality reference genome of *T. intermixta* will provide a valuable resource for investigating the genetic basis of host adaptation and for comparative analyses within Plusiinae, including the closely related species *Trichoplusia ni*.

*T. intermixta* is also a natural host of the polyembryonic parasitoid wasp *Copidosoma floridanum*, which is a unique model for studies on polyembryony, host manipulation, developmental regulation, and parasitoid–host interactions^2^. *C. floridanum* has been extensively studied as a model polyembryonic parasitoid, and different host species have been used for laboratory maintenance in different regions. The North American and Japanese populations have been routinely maintained on *T. ni* and *T. intermixta*, respectively. Although the possibility that Japanese populations can parasitize

*T. ni* cannot be excluded, whether *T. ni* can support the successful development of Japanese populations remains unknown. These observations suggest potential variation in host suitability among geographical populations and highlight the need for further studies on parasitoid–host interactions.

The aforementioned differences in host use underscore the importance of genomic resources for both parasitoids and their hosts. Such resources may facilitate future investigations into host suitability and parasitoid–host interactions. The availability of a high-quality *T. intermixta* genome will provide an essential foundation for studies on host recognition, immune regulation, endocrine interactions, and molecular communication between *C. floridanum* and its hosts. Furthermore, comparative analyses of *T. intermixta* and *T. ni* may help identify host factors associated with susceptibility or resistance to different geographical populations of *C. floridanum*. Consequently, this genomic resource will be valuable for advancing our understanding of parasitoid–host interactions, host specificity, and the evolution of developmental parasitism.

Herein, we generated a genome assembly of *T. intermixta* using PacBio high-fidelity (HiFi) sequencing and Illumina Hi-C data obtained from a single female pupa. The assembly spanned 442.3 Mb. Benchmarking Universal Single–Copy Orthologs (BUSCO) analysis using the lepidoptera_odb12 dataset indicated 98.4% completeness. Hi-C contact maps and synteny comparisons with other lepidopteran genome assemblies supported a near-chromosome-scale scaffold structure. Protein-coding gene models were predicted using BRAKER4 and functionally annotated using Fanflow^3^. The dataset includes raw HiFi and Hi-C reads, the primary genome assembly, predicted gene models, and functional annotations. These resources provide reference sequences for gene identification, read mapping, and comparative genomic analyses of Noctuidae and Lepidoptera species. Moreover, these resources may support future studies on host responses to parasitism and help elucidate the molecular basis of interactions between *T. intermixta* and *C. floridanum*.

## Methods

### Sample collection and library construction

*T. intermixta* was collected in Tokyo, Japan, and has been maintained for successive generations^2^. Its genomic DNA was extracted from the thoracic tissue of a female pupa using a MagAttract HMW DNA Kit (Qiagen Co., Ltd., Valencia, CA, USA). Genomic DNA was fragmented to a target size of 10–15 kb using a Nanobind PanDNA Kit (PacBio, Menlo Park, CA, USA) and subsequently purified using SMRTbell cleanup beads (PacBio, Menlo Park, CA, USA). A sequence library was prepared using the SMRTbell Prep Kit 3.0 (PacBio) and loaded on the Sequel II sequencing plate 2.0 at on-plate loading concentrations of 90 pM. Libraries were sequenced using the SMRTCell 8 M tray on the Sequel IIe platform, with a movie time of 30 h. In total, 23.59 Gb of HiFi reads were obtained from two SMRT cells. The average length of the HiFi reads was 14.1 kb.

Tissue from the head of the same female pupa was processed to prepare the Hi-C library using the Dovetail AssemblyLink Kit (Dovetail Genomics, Scotts Valley, CA, USA) according to the manufacturer’s instructions. Hi-C sequencing was performed using 150-bp paired-end reads on the Illumina NextSeq2000 platform (Illumina, San Diego, CA, USA). In total, 14.41Gb of Hi-C data were obtained.

### Genome assembly and scaffolding

*De novo* genome assembly and quality assessment were performed using Puzzler pipeline v2.0.1^4^. Briefly, PacBio HiFi reads were assembled into the primary contig using hifiasm v0.25.0-r726 with Hi-C reads as an additional input. Haplotigs were purged using purge_dups v1.2.6 with the default parameters^5^. Next, Hi-C reads were aligned to the purged contigs using bwa-mem2 v2.2.1 with the-5SP option^6^. The alignments were filtered using SAMBLASTER v0.1.26^7^ and SAMtools^8^. Filtered alignments were subsequently used to scaffold the contigs using YaHS v1.2.2 with default parameters^9^.

### Data Record

The dataset comprises raw sequencing reads, genome assemblies, and gene annotations. All raw sequence data for genome assembly (PacBio HiFi reads and Hi-C reads) were deposited in the DNA Data Bank of Japan under the accession numbers DRR1144942 and DRR1144943. WGS project are available in FASTA format under the accession numbers BAANQY010000001-BA ANQY010000119. The genome annotation files deposited in Figshare include gene models in GFF3 format and predicted amino acid sequences in FASTA format.

### Technical Validation

The assembly generated without purge_dups had a BUSCO completeness of 98.5%, with 48.6% single-copy and 49.9% duplicated BUSCOs. In the final primary assembly generated with purge_dups, BUSCO completeness was 98.4%, and the proportion of duplicated BUSCOs decreased to 0.4%. This decrease was consistent with the removal of redundant haplotigs.

Consensus quality (QV) and k-mer completeness were assessed with Merqury using k-mers derived from HiFi reads. The final primary assembly had a QV of 68.7 and a k-mer completeness of 80.8%. The sequences removed by purge_dups had a QV of 65.2 and a k-mer completeness of 41.9%. When evaluated together, the primary assembly and the purged sequences had a combined QV of 67.2 and accounted for 99.5% of the reliable k-mers in the HiFi reads. The lower k-mer completeness of the primary assembly was consistent with the exclusion of alternative haplotype sequences from the diploid sample.

### Data availability

All raw sequencing data generated in this study, including Illumina short reads for Hi-C and HiFi reads, have been deposited in the DNA Data Bank of Japan (DDBJ) Sequence Read Archive under accession numbers DRR1144942^41^ and DRR1144943^42^. The genome assembly has been deposited in the whole-genome shotgun (WGS) project under BAANQY010000001-BAANQY010000119. Gene models predicted by BRAKER4 (GFF3 and FASTA formats) and functional annotations using Fanflow are available on figshare (https://doi.org/10.6084/m9.figshare.35099401).

### Code availability

All the programs and pipelines were executed according to their official manuals or help pages. The version and parameters used in our analysis are provided in the Methods section. No custom scripts were used for this study.

## Results and Discussions

### Assessment of genome assembly quality

Assembly statistics were calculated using QUAST (Table 1). The final assembly spanned 442.3 Mb across 119 scaffolds, with a GC content of 37.17% and an L90 of 31. In contrast, the number of scaffolds in other Plusiinae genome assemblies ranges from 28 to 32^10^. Gaps were introduced at 47 sites during scaffolding. Gene completeness was assessed against the lepidoptera_odb12 dataset using BUSCO v5.8.3^11^ (Figure 1). The assembly accuracy was assessed using Merqury v1.3^12^.

**Figure 1.**
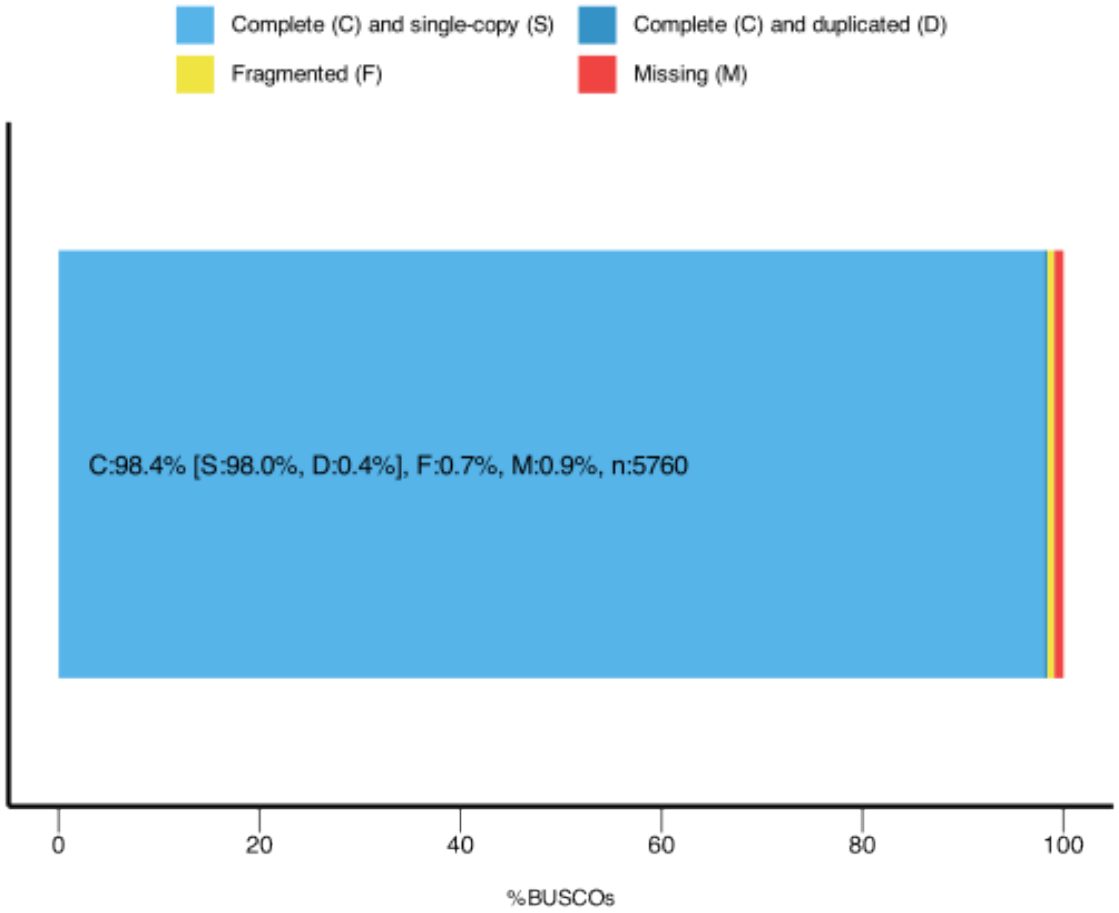
BUSCO assessment of genome assembly completeness. The assembly was assessed with BUSCO v5.8.3 using the lepidoptera_odb12 dataset (5,760 ortholog groups). The stacked bar shows the percentage of BUSCO groups classified as complete single-copy, complete duplicated, fragmented, or missing.

**Table 1.**
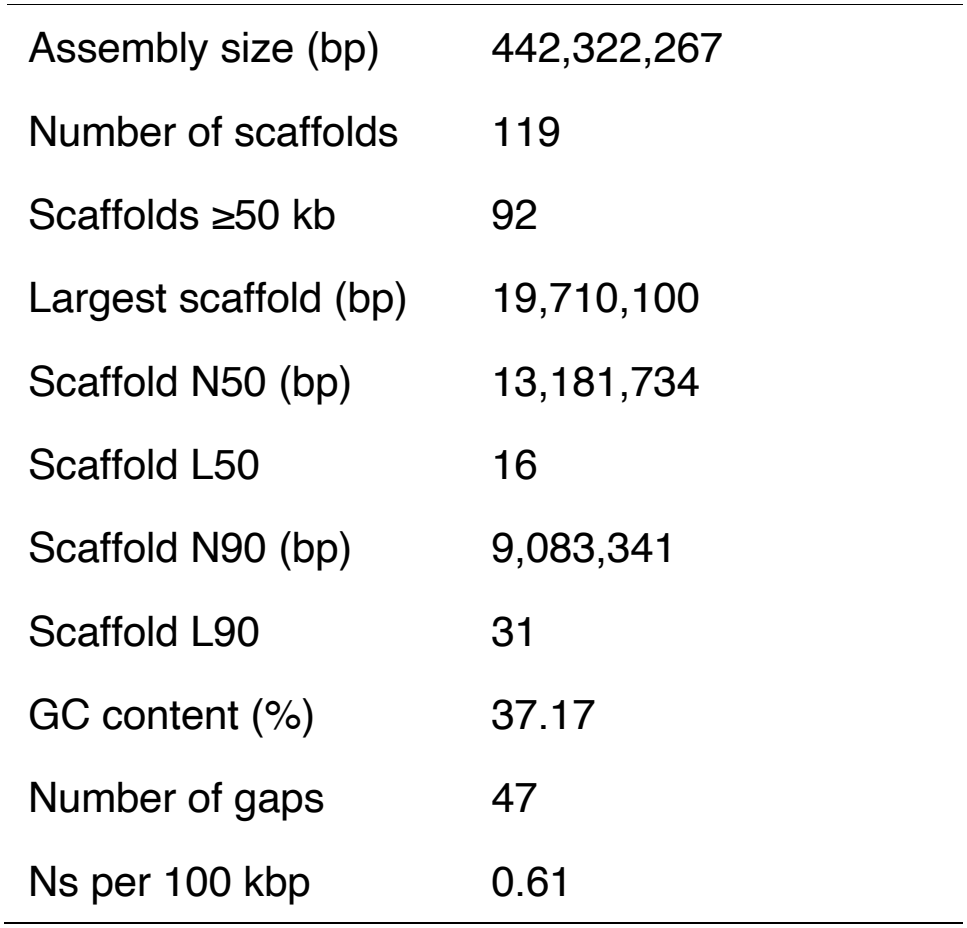
Assembly statistics.

|  |  |
|---|---|
| Assembly size (bp) | 442,322,267 |
| Number of scaffolds | 119 |
| Scaffolds ≥50 kb | 92 |
| Largest scaffold (bp) | 19,710,100 |
| Scaffold N50 (bp) | 13,181,734 |
| Scaffold L50 | 16 |
| Scaffold N90 (bp) | 9,083,341 |
| Scaffold L90 | 31 |
| GC content (%) | 37.17 |
| Number of gaps | 47 |
| Ns per 100 kbp | 0.61 |

### Validation for scaffolding

The Hi-C contact maps of scaffolds longer than 1 Mb were visualized using HapHiC^13^ (Figure 2). Strong intra-scaffold signals were observed across scaffolds, particularly for scaffolds 1–32.

**Figure 2.**
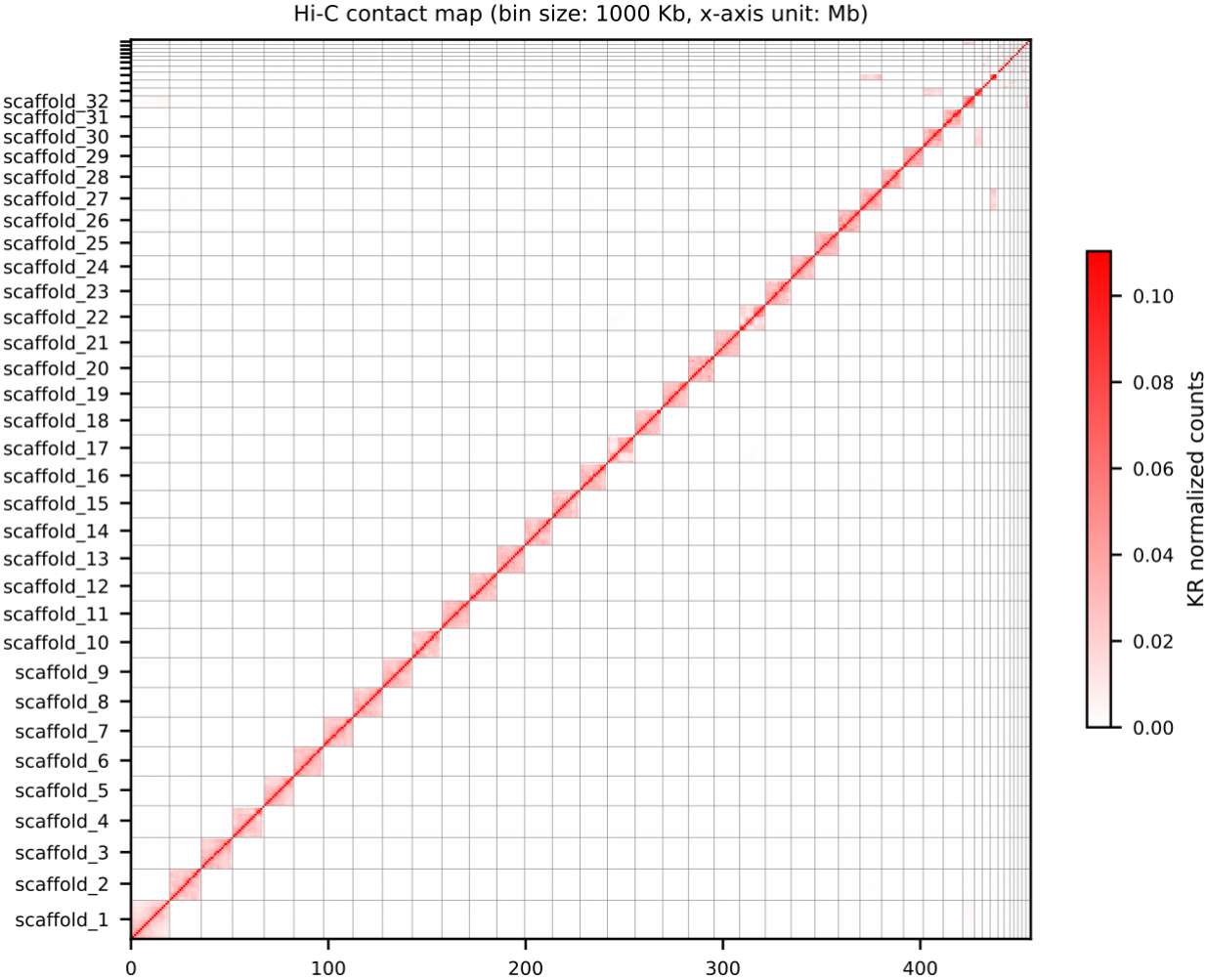
Contact map of the *T. intermixta* genome assembly. Contacts were grouped into 1 Mb bins and normalized using the Knight–Ruiz method. The color scale indicates normalized contact counts.

Synteny between the present assembly and those of other Noctuidae species was analyzed to evaluate the scaffolding quality. Gene prediction was performed using BRAKER4^14–22^ for synteny analysis. OrthoDB protein sets of Arthropoda^23^ (https://bioinf.uni-greifswald.de/bioinf/partitioned_odb11/, accessed on June 1, 2026) were used as extrinsic evidence in BRAKER4. Transposable elements were identified during BRAKER4 execution (Table 2). RepeatModeler^24^/RepeatMasker^25^ identified 166.32 Mb of repetitive sequences, accounting for 37.6% of the 442.3-Mb genome assembly. Synteny analysis was performed using GENESPACE^26^ to assess the scaffolding completeness of the *T. intermixta* genome assembly. Protein sequences and annotations of other noctuid moths and *Bombyx mori* were obtained from previously published RefSeq or high-quality genome assemblies: GCF_030269925.1 (*Bombyx mori*)^27^, GCF_023101765.2 (*Spodoptera frugiperda*)^28^, GCF_022581195.2 (*Helicoverpa zea*)^29^, GCA_029852875.1 (*Mythimna loreyi*)^30^, and GCA_905147745.1 (*Phlogophora meticulosa*)^31^. A protein FASTA sequence of *P. meticulosa* was downloaded from InsectBase 3.0^32^ (https://insect-genome.com/data/genome/Phlogophora_meticulosa/Phlogophora_meticulosa.anno.pep.fa). Five comparative genome assemblies are listed at the chromosomal level in the NCBI database. The completeness of the proteomes used in synteny analysis was assessed using BUSCO (Figure 3a). The BUSCO completeness of all species was >92%, indicating the high-quality genomes used in this study. Synteny-based comparisons demonstrated that most *T. intermixta* scaffolds showed one-to-one correspondence with scaffolds in the five chromosome-level reference genomes (Figure 3b). Based on these synteny patterns and the contact map (Figure 2), the *T. intermixta* assembly was considered to be near the chromosome level. Scaffolds 1 and 32 of the *T. intermixta* assembly were homologous to the Z chromosomes of other species. Evidence of Z chromosomes for each species was obtained from previous studies (*B. mori, S. frugiperda, H. zea*, and *M. loreyi*)^33–36^ or the NCBI database (*P. meticulosa*).

**Figure 3.**
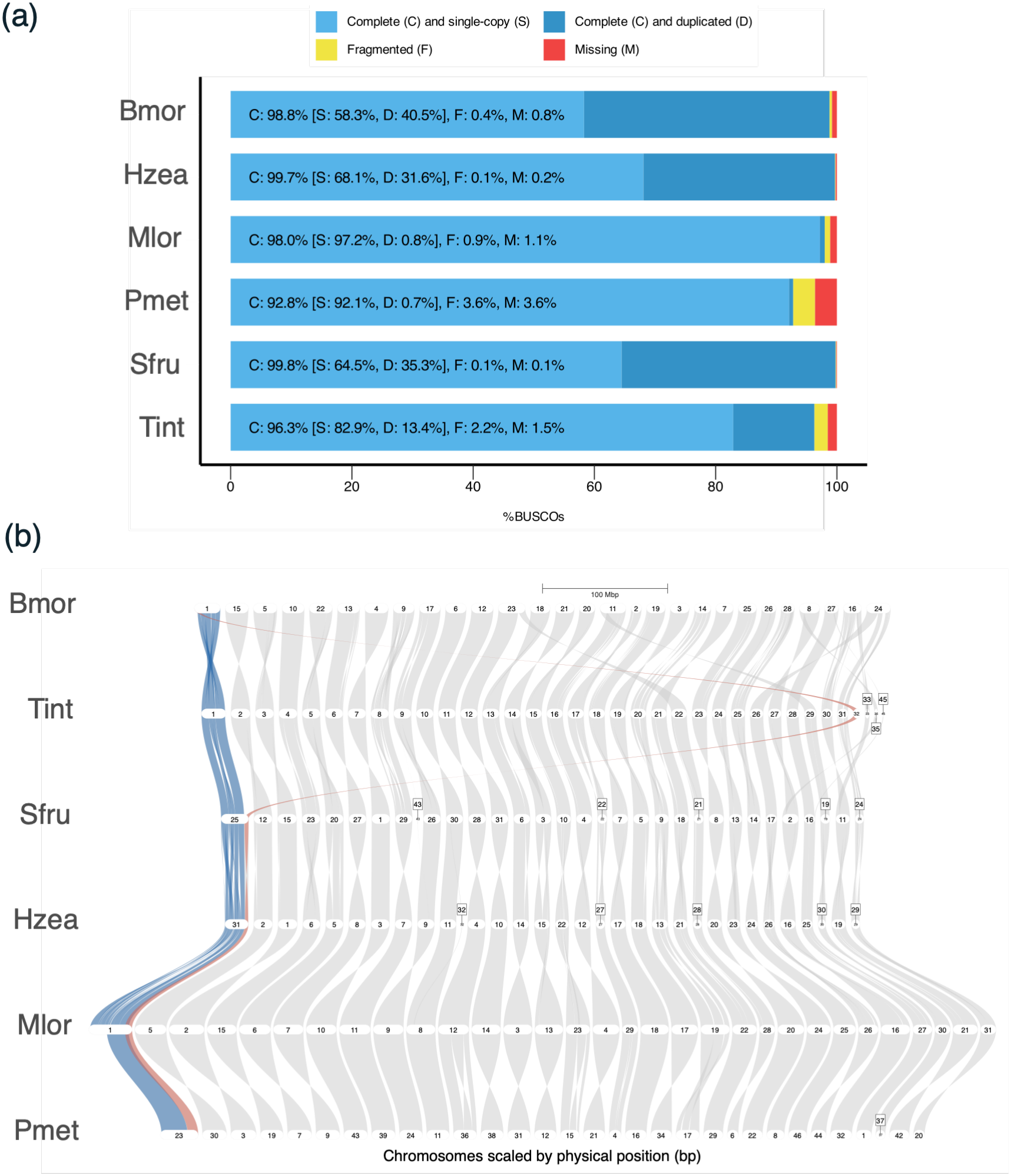
Chromosome-level synteny among six lepidopteran species. (a) BUSCO completeness of the proteomes used in the synteny analysis. (b) A GENESPACE riparian plot showing, from top to bottom, *Bombyx mori* (Bmor), *Thysanoplusia intermixta* (Tint, this study), *Spodoptera frugiperda* (Sfru), *Helicoverpa zea* (Hzea), *Mythimna loreyi* (Mlor), and *Phlogophora meticulosa* (Pmet). Chromosomes and scaffolds are drawn to scale in base pairs, and ribbons connect corresponding syntenic blocks. Blue ribbons highlight synteny involving the known Z chromosomes of the comparison species and Tint scaffold 1, a candidate Z chromosome. Red ribbons highlight synteny involving Tint scaffold 32. All other syntenic links are shown in gray.

**Table 2.**
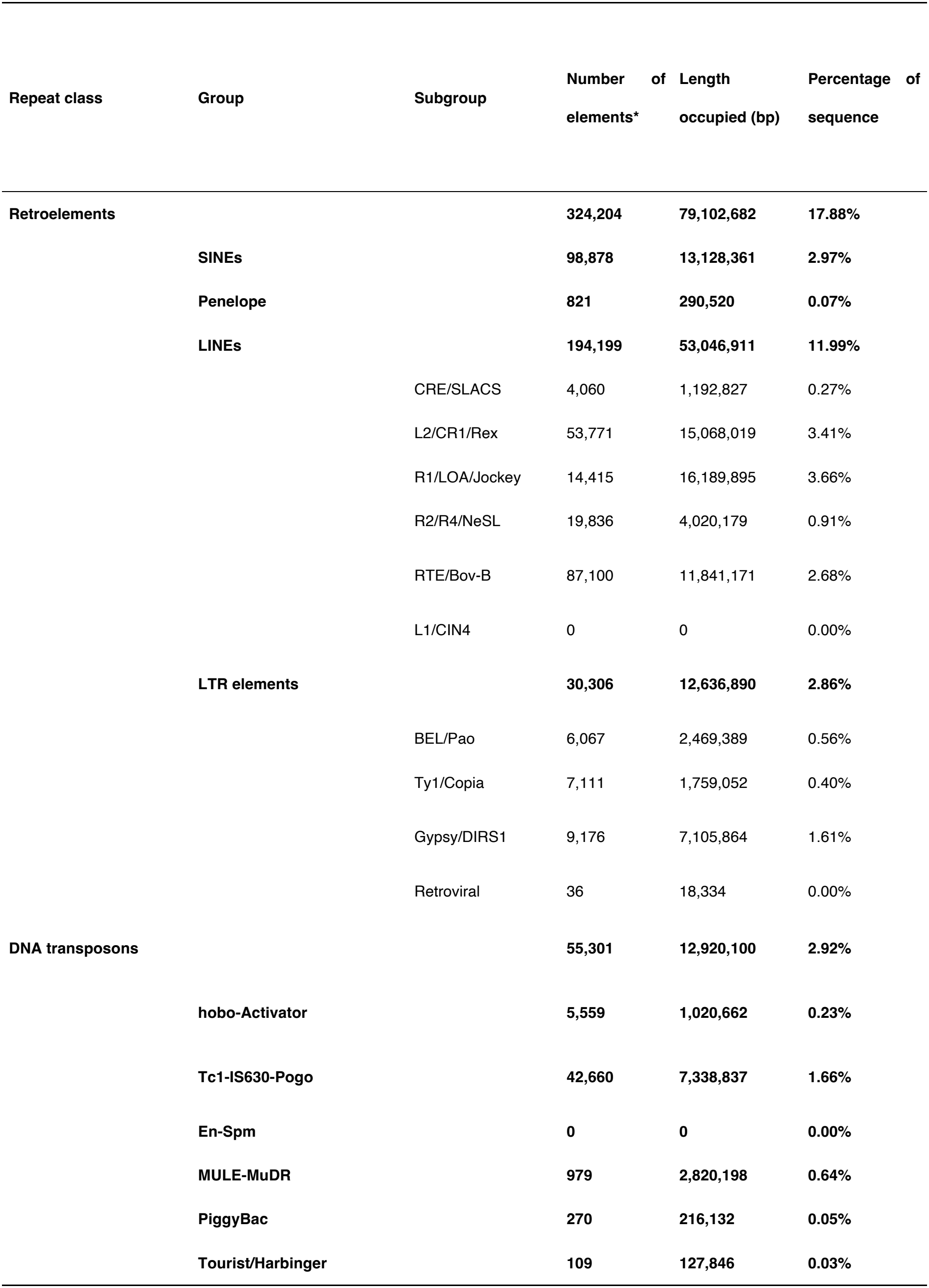
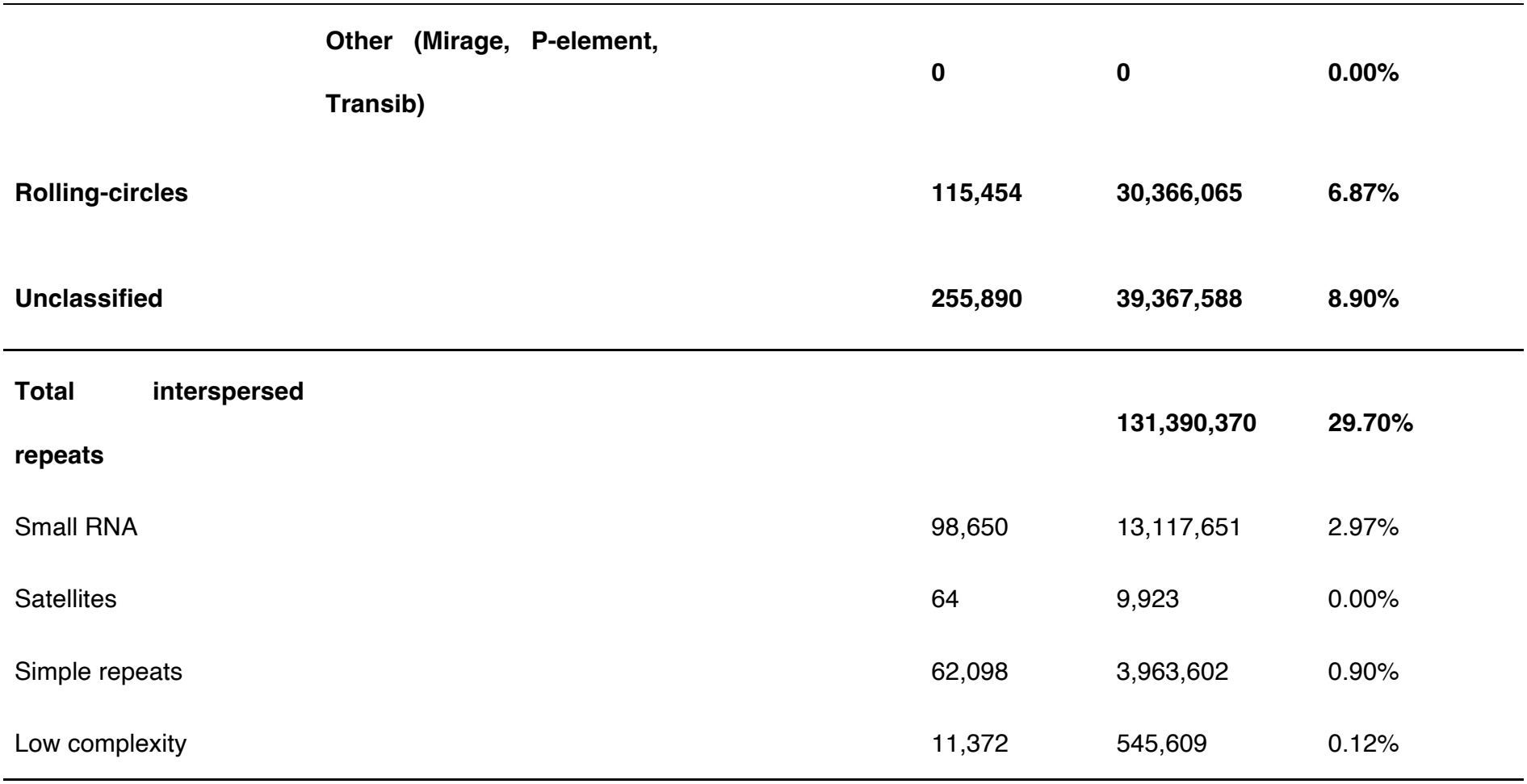
RepeatModeler/RepeatMasker summary.

The *T. intermixta* primary assembly was screened for the conserved telomeric repeat motif TTAGG and its reverse complement CCTAA ^37^ using TIDK v0.2.63^27^. Counts for the two motifs were summed in each 10-kb window. A scaffold end was scored as having a telomeric repeat signal if at least one window overlapping the terminal 20 kb region contained a total of 100 or more motifs.

Scaffolds 1–32 were divided into consecutive 100-kb windows, with shorter final windows retained. Each BRAKER-predicted gene was counted once in the window containing its lower genomic coordinate in the GFF3 annotation. Gene counts were expressed per 100 kb by dividing each count by the actual window length in base pairs and multiplying by 100,000. A circular plot was generated using PyCirclise v1.10.1^38^. The filled orange circles mark the scaffold ends that meet the threshold for a telomeric repeat signal, and the open circles mark the remaining ends.

Telomeric repeat peaks were detected at both ends of 16 scaffolds, and only at one end of 14 scaffolds. No telomeric repeat peaks meeting the detection threshold were detected at either end of the remaining two scaffolds (Figure 4). Together with the contact map and synteny comparisons, these results support the near-chromosome-scale assembly of *T. intermixta*.

**Figure 4.**
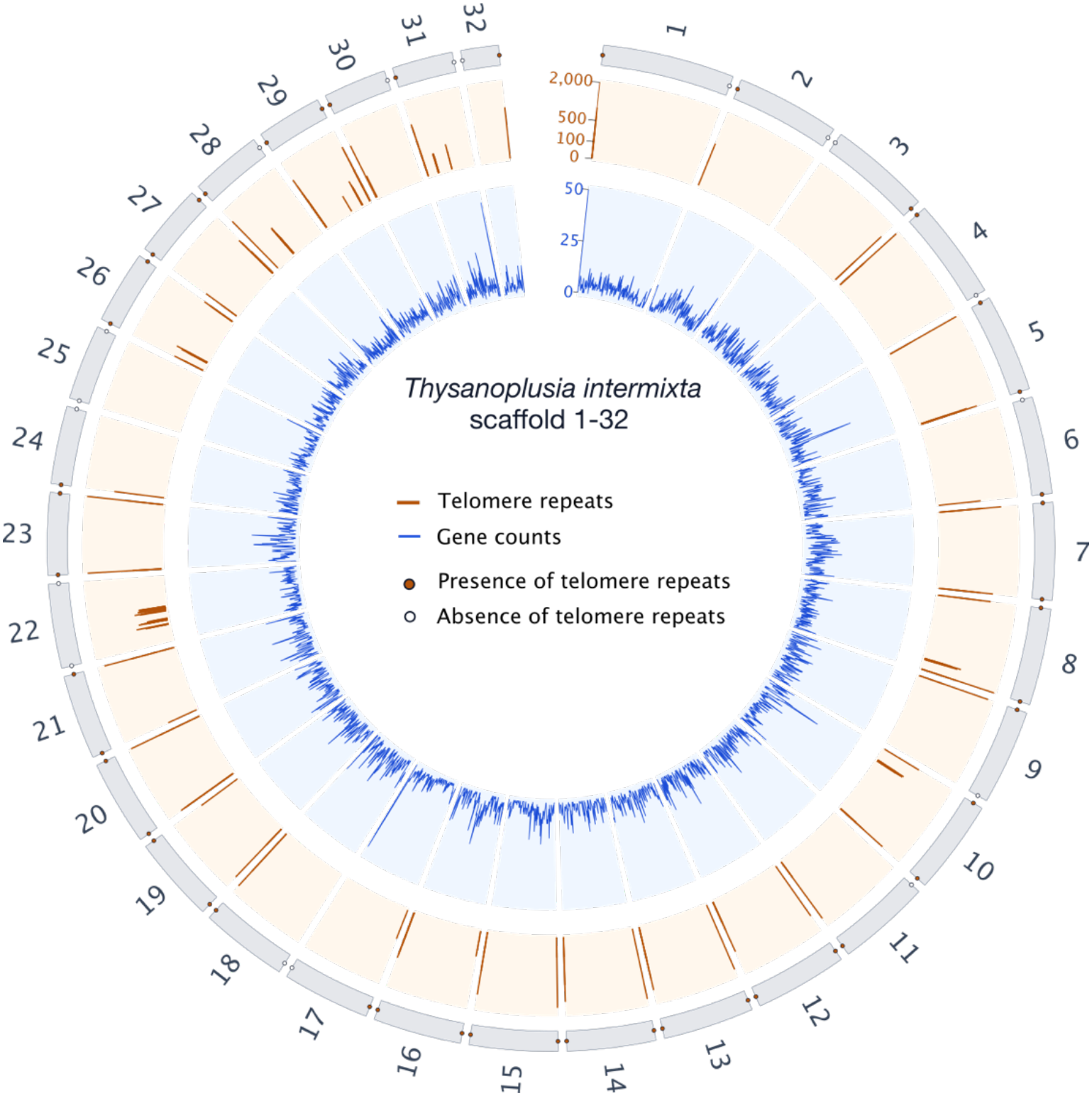
Distribution of telomeric repeats and predicted genes across the *Thysanoplusia intermixta* primary assembly. Scaffolds 1–32 are arranged around the circle with arc lengths proportional to their sequence lengths. The orange track shows positions containing at least 100 TTAGG/CCTAA repeats per 10-kb window, as detected by TIDK; peak heights are proportional to the square root of the repeat count. The blue track shows the number of BRAKER-predicted genes per 100-kb window. Circles at scaffold ends indicate whether at least 100 telomere repeats are present within the terminal 20 kb; white circles indicate that no window meets this threshold.

### Functional annotation of predicted genes in *T. intermixta*

The longest predicted protein isoform from each *T. intermixta* gene was selected for functional annotation using a workflow adapted from Fanflow4Insects^1^. Protein sequences were searched against reference proteomes from *Homo sapiens* (GRCh38, Ensembl release 116), *Drosophila melanogaster* (BDGP6.54, Ensembl Metazoa release 63), *Caenorhabditis elegans* (WBcel235, Ensembl Metazoa release 63), and *B. mori*, as well as UniProtKB/Swiss-Prot sequences, using GGSEARCH v36.3.8i (https://fasta.bioch.virginia.edu/, accessed on July 19, 2023). Human, fly, nematode, and Swiss-Prot FASTA files were downloaded on September 4, 2026. *B. mori* protein sequences were obtained from Ensembl (assembly GCF_030269925.1, RefSeq-derived gene set 2024_08; accessed on November 25, 2026)^39^. An E-value cutoff of 0.1 was used for the GGSEARCH searches. The predicted proteins were also screened against Pfam-A v38.2^40^ using hmmscan in HMMER v3.4 with an E-value cutoff of 10^−10^. Of the 19,638 predicted genes, 18,287 (93.12%) had at least one match to a reference protein or a Pfam profile. This included 324 genes for which only one Pfam-domain match was detected. No matches were detected for the remaining 1,351 genes (6.88%) (Table 3).

**Table 3.** Functional annotation summary.

| Reference | Hit count | Hit ratio (%) |
|---|---|---|
| *H_sapiens* | 12617 | 64.25 |
| *D_melanogaster* | 11630 | 59.22 |
| *B_mori* | 14016 | 71.37 |
| *C_elegans* | 10082 | 51.34 |
| Uniprot | 13929 | 70.93 |
| Pfam only; no reference hit | 324 | 1.65 |
| No reference or Pfam hit | 1351 | 6.88 |
| Total proteins | 19638 | 100 |

## Acknowledgements

We would like to thank all laboratory members at Hiroshima University for their valuable comments. Computations were partially performed on the NIG supercomputer at the ROIS National Institute of Genetics.

## Author contributions

K.T., H.T., and H.B. coordinated and designed the study. T.S. conducted the sampling of *Thysanoplusia intermixta*. K.T and M.K. performed sequencing and *de novo* assembly. K.T. performed the bioinformatic analyses and generated figures and tables. K.T., T.S., and H.T wrote the first draft of the manuscript. All authors reviewed, edited, and approved the final manuscript.

## Competing interests

The authors declare no competing interests.

## Funding

This work was supported by JST COI-NEXT (JPMJPF2010) to H.B.

## Notes

https://doi.org/10.6084/m9.figshare.35099401

### Competing Interest Statement

The authors have declared no competing interest.

